# Population-level feedback laws for robust fraction control in multicellular systems

**DOI:** 10.64898/2026.12.21.775947

**Authors:** Xinying Ren

## Abstract

Multicellular systems maintain collective function by regulating the fractions of cells in distinct functional states. Population composition, however, can be disrupted by growth-rate differences between states, loss of regulatory responsiveness, and selective injury to certain states. Here, we develop a control-theoretic framework that treats population density and cell-state fraction as distinct controlled variables. Within this framework, composition-dependent switching provides the population-level feedback necessary and sufficient for robust and tunable fraction control under growth heterogeneity. This feedback compensates for non-responsive cell disturbance by redistributing the remaining responsive cells, while selective elimination and repair can restore responsive capacity when non-responsive cells persist. As injury increasingly depletes a functional state, recovery shifts from proliferation of surviving functional cells toward conversion of cells from an alternative state. A pancreatic endocrine model illustrates this transition through insulin–glucose feedback and recruitment from the remaining *α*-cell reservoir after severe *β*-cell loss. Finally, we derive a quantitative principle showing that strong signal production difference and sensitive switching between states enable cells to sense composition and generate robust, high-gain feedback. These control laws provide a systematic foundation for understanding how cell-state plasticity supports population homeostasis and for engineering multicellular systems that adapt to perturbations.

## Introduction

Cell populations achieve collective function by regulating both population size and the fractions of cells in distinct functional states. Such fraction control supports adaptation and homeostasis across diverse biological contexts, including microbial bet-hedging (1), heterogeneous immune responses (2), and tissue maintenance (3). Population composition can be adjusted through cell-state transitions, ranging from metabolic and phenotypic switching in microbes (4, 5) to differentiation and lineage plasticity in mammalian tissues (6).

Maintaining a stable target fraction is challenging when cell states differ in fitness. Even small growth-rate differences can drive persistent compositional drift and, in extreme cases, allow one state to dominate (7). Disrupted cell-state composition is often associated with metabolic dysfunction (8, 9), chronic inflammation (10), and cancer (11, 12). In engineered populations, defective or cheater cells can escape regulation and destabilize the system (13, 14). These disturbances motivate feedback mechanisms that sense composition errors and adjust cellular responses to restore the target fraction.

Many established population-level feedback mechanisms act on population density. Resource limitation (15), contact inhibition (16), and programmed cell death (17) can stabilize population size. Feedback on individual population abundances can also regulate their relative fractions (18, 19). However, feedback on total density that acts equally across states does not directly correct fitness-driven compositional drift. Recent synthetic switches and programmable cell-fate branching provide external control over cell states (20, 21), but their open-loop implementations do not automatically compensate for disturbances and fraction deviations.

A central challenge is that population fraction is a collective, relative variable that individual cells cannot measure directly or infer from their own state alone in a heterogeneous population. Although cells can infer population density from their environment and shared signals (13, 22), fraction control requires signals that distinguish relative state abundance from total density and activate compensatory responses in the appropriate cell states. Nevertheless, natural tissues can respond to functional loss of certain states through compensatory cell-state transitions. Pancreatic *α*- and *δ*-cells can acquire insulin-producing states after *β*-cell loss (23, 24). Similarly, hepatocytes can undergo Notch-signaling-dependent conversion into biliary cells (25), while biliary cells can generate hepatocytes during chronic liver injury (26). These examples suggest that state-specific signaling can couple population fraction to cell-state switching in individual cells. Therefore, the key control question becomes which feedback laws and signaling architectures can achieve composition sensing and drive compensatory switching for robust, tunable fraction control under such growth heterogeneity and functional loss.

Here, we develop a control-theoretic framework that treats population fraction and density as distinct controlled variables. We first demonstrate that composition-dependent switching generates restoring feedback whose gain governs local recovery, with higher gain reducing sensitivity to growth-induced compositional drift. Persistent non-responsiveness and selective injury reveal two population-level failure modes that intracellular regulation alone cannot resolve. In these settings, state-specific signaling can mediate compensation by redistributing responsive cells between states or replenishing functional cells from an alternative state pool. Our analysis shows how strong differences in signal production between states enable high-gain feedback on composition when switching, rather than growth, responds sensitively to the signal. By linking intracellular cell-state transitions, cell-to-cell signaling and population dynamics, this framework defines the cross-scale conditions under which fraction control remains robust to diverse population-level failures. It can also guide the design of multilayered feedback for population-level adaptation to complex disturbances in engineered multicellular systems.

## Results

### Population composition is intrinsically fragile to growth heterogeneity

We first consider a minimal population with two cell states, *A* and *B*, with densities *n*_*A*_(*t*) and *n*_*B*_(*t*) (Fig. 1A). Cells grow, die, and switch between states according to

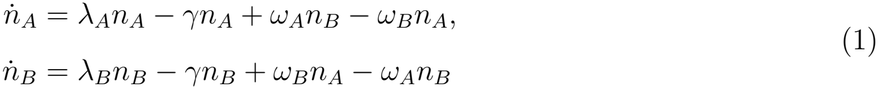

where *λ*_*i*_ is the growth rate of state *i, γ* is a common death rate, and *ω*_*A*_ and *ω*_*B*_ are the switching rates into states *A* and *B*, respectively.

**Fig. 1.**
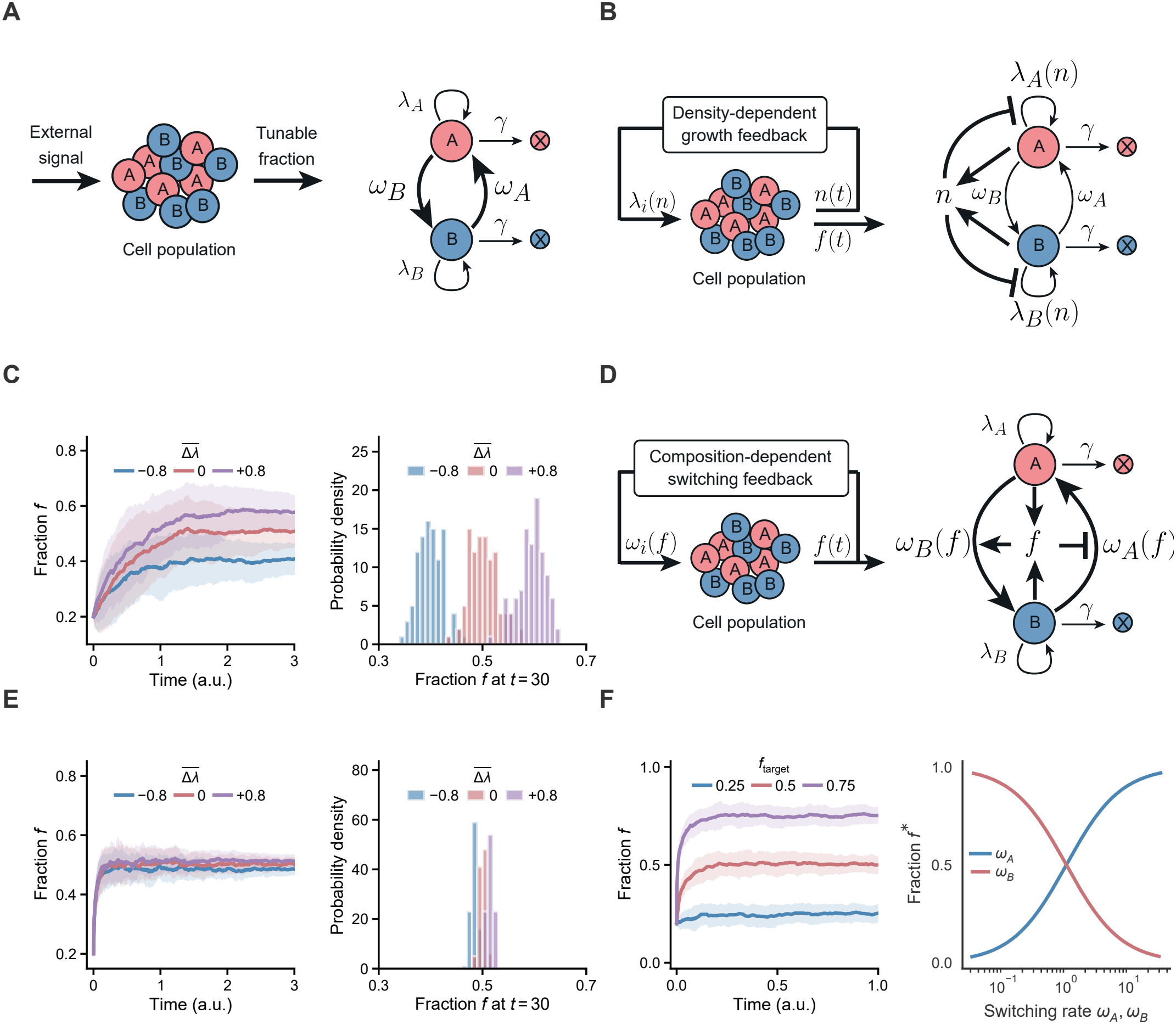
Open-loop control, density-dependent growth feedback, and composition-dependent switching feedback in a two-state population. (A) Schematic of the two-state population model with an external signal input. (B) Schematic of density-dependent growth feedback. (C) Simulated trajectories and endpoint distributions of the state-*A* fraction *f* under proportional growth feedback, *λ*_*i*_(*n*) = *λ*_*i*0_ − *βn*, and constant switching rates, *ω*_*A*_ = *ω*_*B*_ = 1. The growth-rate difference Δ*λ* = *λ*_*A*_ − *λ*_*B*_ was sampled across realizations from a Gaussian distribution with means of −0.8, 0, or 0.8 and a common SD of 0.2. Positive and negative growth differences shift *f* above and below the target of 0.5, respectively. (D) Schematic of composition-dependent switching feedback. (E) Simulated fraction trajectories and endpoint distributions under the same growth differences as in (C), with density-dependent growth feedback and composition-dependent switching rates 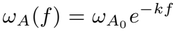 and 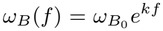. At *k* = 10, the baseline rates are chosen such that *ω*_*A*_(0.5) = *ω*_*B*_(0.5) = 1. (F) Varying the baseline switching rates at *k* = 10 sets target fractions of 0.25, 0.5, and 0.75 under a growth difference with mean 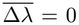 and SD 0.2 (left). The right panel shows how the deterministic steady-state fraction *f* * varies with either switching rate 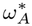 or 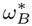 at Δ*λ* = 0. In (C), (E), and (F, left), lines show means and shading indicates *±*1 sample SD across 100 independent stochastic simulations per condition. Simulations include independent square-root abundance noise and anticorrelated switching noise. Histograms in (C) and (E) show endpoint fractions at *t* = 30.

To separate population size from composition, we define the total density *n* = *n*_*A*_ + *n*_*B*_ and the fraction of state *A, f* = *n*_*A*_*/n*. Their dynamics are

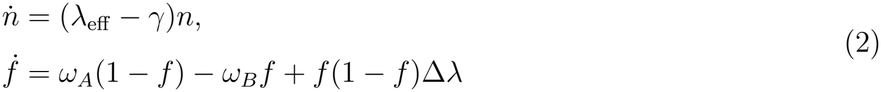

where *λ*_eff_ = *fλ*_*A*_ + (1 − *f*)*λ*_*B*_ and Δ*λ* = *λ*_*A*_ − *λ*_*B*_. Model assumptions and analytical methods are described in *Materials and Methods, Population models and analysis*.

In open loop, both density and composition are fragile. When Δ*λ* = 0, the steady-state fraction is

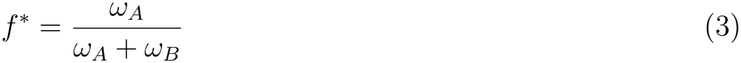

When Δ*λ*≠ 0, the growth difference shifts *f*\* toward the faster-growing state. At the same time, total density grows or declines unless *λ*_eff_ = *γ* (Fig. S1). Open-loop control therefore requires separate fine-tuning of population density and fraction.

Density-dependent growth, *λ*_*i*_ = *λ*_*i*_(*n*), can stabilize total population density when *∂*_*n*_*λ*_eff_(*n*\*) < 0 (Fig. 1B; Fig. S2A). However, once *n* reaches *n*\*, the fraction dynamics still retain the growth difference Δ*λ*(*n*\*). Stochastic simulations of proportional growth feedback *λ*_*i*_(*n*) = *λ*_*i*0_ − *βn* confirm that density homeostasis is preserved while growth heterogeneity shifts and broadens the steady-state distribution of *f* (Fig. 1C; Figs. S2B). Such density feedback can arise from resource limitation (27), spatial constraints (28), signal-mediated proliferation (29), and programmed apoptosis (30). These mechanisms can maintain population size, but they do not generally prevent compositional drift. Density and fraction therefore require distinct population-level feedback mechanisms.

### Composition-dependent switching provides robust and tunable fraction control

Because switching directly shapes fraction dynamics (Eq. (2)), we therefore consider composition-dependent switching rates, *ω*_*i*_ = *ω*_*i*_(*f*) (Fig. 1D). Negative composition feedback can be implemented through *∂*_*f*_ *ω*_*A*_ < 0 and *∂*_*f*_ *ω*_*B*_ > 0, so that an increase in the fraction of state *A* suppresses switching into *A* and promotes switching out of *A*.

Assuming that composition adjusts much faster than density, we treat *n* ≃ *n*\* as fixed and linearize the fraction dynamics around an interior equilibrium 0 < *f*\* < 1:

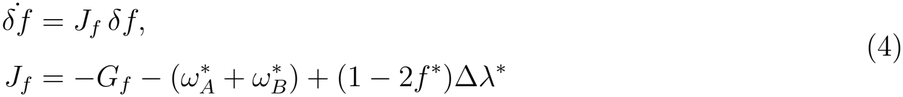

where 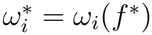, Δ*λ*\* = Δ*λ*(*n*\*), and

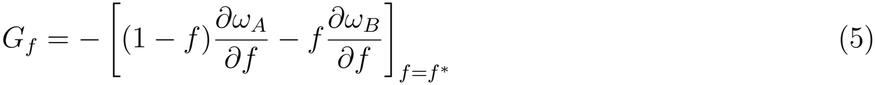

is the composition feedback gain. Varying growth difference at fixed density gives the absolute fraction sensitivity and its normalized form:

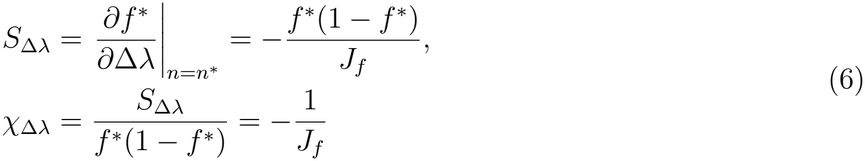

where *χ*_Δ*λ*_ measures the relative response of the equilibrium state-abundance ratio to growth difference. At a stable equilibrium, composition feedback contributes *G*_*f*_ to the local restoring rate −*J*_*f*_, linking faster recovery to reduced sensitivity to growth difference. Compared with open-loop control and density feedback alone, combined switching feedback reduces fraction sensitivity and stabilizes both population composition and total density (Figs. S1C, S2C, and S3B).

At fixed density, we assume that *λ*_*i*_ = *λ*_*i*_(*n*) and that growth difference varies independently of the switching laws. The equilibrium switching rates satisfy 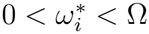 for a common finite bound Ω.

#### Theorem 1

**(Necessity and sufficiency of high-gain composition feedback)**. At any interior equilibrium, the local restoring rate satisfies

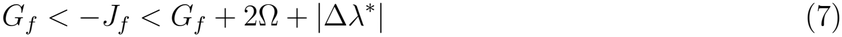

Consequently, for any linearly stable interior equilibria with bounded growth difference,

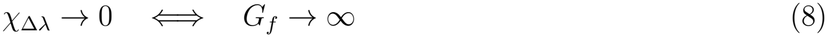

Fraction-independent switching (*G*_*f*_ = 0) imposes a strictly positive lower bound on normalized sensitivity, *χ*_Δ*λ*_ > 1*/*(2Ω + |Δ*λ*\*|). Conversely, positive composition feedback gain (*G*_*f*_ > 0) guarantees local asymptotic stability and 0 < *χ*_Δ*λ*_ < 1*/G*_*f*_. Thus, both normalized and absolute fraction sensitivities vanish in the high-gain limit (*Supplementary Materials*, section S1.4, *Proof of necessity and sufficiency*).

For numerical analysis, we use 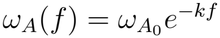 and 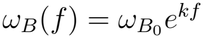. The feedback gain becomes

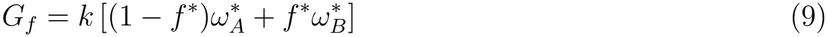

which is directly controlled by parameter *k*. In stochastic simulations, composition feedback suppresses growth-induced fraction drift and variability while population density remains independently stabilized (Fig. 1E; Fig. S3C). Adjusting the baseline switching rates tunes the target fraction across a broad range while preserving robustness to growth difference (Fig. 1F; Fig. S3D). Increasing the parameter *k* substantially reduces the absolute fraction sensitivity compared to density feedback (Fig. S3E). Composition-dependent switching therefore separates target tuning from robustness, with baseline switching setting the target fraction and feedback gain setting its robustness.

However, growth heterogeneity is not the only source of compositional failure. Cells may remain in the population but lose responsiveness to regulatory signals through mutations (31) or epigenetic silencing (32). Injury can also selectively deplete a functional state. We next ask how composition feedback compensates for these two forms of functional loss.

### Composition feedback compensates for persistent non-responsiveness through state redistribution

We first consider responsive *B* cells that irreversibly enter a non-responsive state *B*′ at rate *ξ* (Fig. 2A; *Materials and Methods, Persistent non-responsiveness*). Cells in *B*′ remain in the population and may continue to grow, but they no longer respond to composition feedback or switch between states *A* and *B*. This process reduces responsive capacity and creates a persistent subpopulation with distinct growth dynamics.

**Fig. 2.**
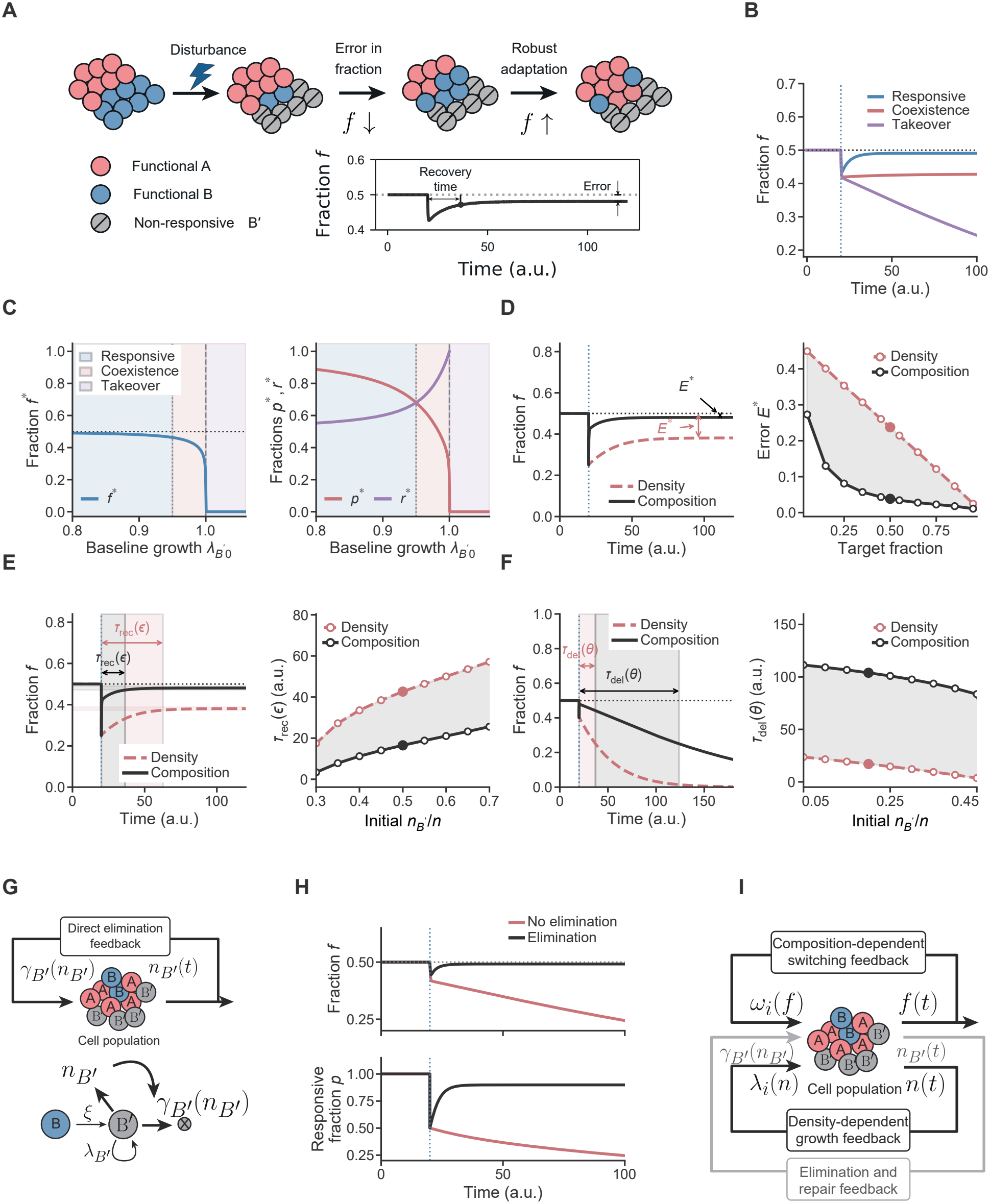
Composition feedback compensates for persistent non-responsive subpopulations. (A) Schematic of the emergence of non-responsive *B*′ cells and compensatory redistribution of responsive cells. (B) Simulated fraction trajectories for three regimes. Baseline growth rates 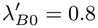, 0.98, and 1.01 yield responsive-cell dominance, coexistence, and *B*′ takeover, respectively, with 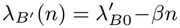. (C) Equilibrium global fraction *f* * = *p*\**r*\*, responsive fraction *p*\*, and state-*A* fraction within the responsive pool *r*\* as 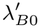 varies. At takeover, *p*\* = 0 and *r*\* is undefined. (D–F) Example trajectories (left) and parameter scans (right) compare density feedback alone with combined composition-dependent switching (*k* = 10). Composition feedback reduces the steady-state error *E*\* = |*f*\* − *f*_target_|/*f*_target_ across target fractions (D), shortens recovery during coexistence (E), and delays collapse during takeover (F). The scans in (E) and (F) vary the initial non-responsive fraction *n*_*B′*_ */n*. Recovery time is measured from disturbance onset until *f* enters and remains within 2% of its post-disturbance equilibrium for each model. Collapse time is measured from disturbance onset until *f* falls to 0.5*f*_target_. Filled symbols mark the parameter values used for the example trajectories. (G) Schematic of selective elimination of *B*′ cells through the density-dependent death rate *γ*_*B′*_ (*n*_*B′*_) = *η n*_*B′*_ */*(*n*_*B′*_ + *K*_*B′*_). The selective-elimination term adds to the common baseline death rate *γ*. (H) Simulated global fraction *f* (top) and responsive capacity *p* (bottom) under the takeover condition in (B). Adding selective elimination (*η* = 0.5) preserves responsive capacity and supports recovery of *f* compared with *η* = 0. (I) Layered control of density, composition, and responsive fraction. All simulations are deterministic. Vertical dotted lines mark disturbance onset at *t* = 20. Horizontal dotted lines indicate the pre-disturbance target fraction *f*_target_.

Defining *n* = *n*_*A*_ + *n*_*B*_ + *n*_*B′*_, we introduce

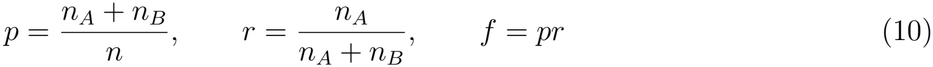

Here, *p* is the responsive fraction of the total population, and *r* is the internal fraction of state *A* within the responsive pool. With an equal death rate *γ*, the dynamics are

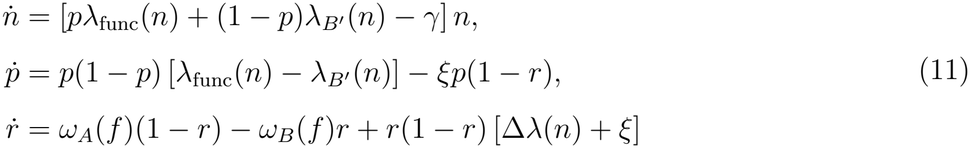

where *λ*_func_ = *rλ*_*A*_ + (1 − *r*)*λ*_*B*_, Δ*λ* = *λ*_*A*_ − *λ*_*B*_, and *λ*_*B′*_ is the growth rate of non-responsive cells.

Numerical analysis identifies three steady-state regimes as *B*′ fitness increases: responsive-cell dominance (*p*\* ≈ 1), coexistence (0 < *p*\* < 1), and *B*′ takeover (*p*\* → 0) (Fig. 2B). A nonzero responsive population requires

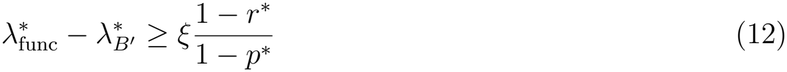

Thus, responsive-cell fitness must balance the continuous loss into *B*′. Higher rates of growth *λ*_*B′*_ or loss of responsiveness *ξ* from *B* cells lead to larger deviation in population fraction *f*\* (Fig. S4A,B). In the responsive-dominated and coexistence regimes, composition feedback shifts the remaining responsive cells toward state *A* as *p*\* declines, resulting in an increase in *r*\* that buffers the global fraction *f*\* = *p*\**r*\* (Fig. 2C).

Composition feedback therefore reduces the steady-state error 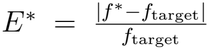 across a broad range of disturbances and target fractions (Fig. 2D). Density feedback alone cannot produce this redistribution and recovery (Fig. S4C,D). In addition, a larger feedback gain further reduces this steady-state error (Fig. S4E).

Composition feedback also improves transient dynamics. We define *τ*_rec_(*ϵ*) as the time for *f* (*t*) to enter and remain within a relative tolerance *ϵ* of its post-disturbance steady state. Simulations show that composition feedback shortens recovery across a broad disturbance range (Fig. 2E). Even when high-fitness *B*′ cells eventually dominate, composition feedback prolongs *τ*_del_(*θ*), the time before *f* (*t*) falls below *θf*_target_, compared with density feedback alone (Fig. 2F). Higher feedback gain further decreases *τ*_rec_(*ϵ*) and increases *τ*_del_(*θ*) (Fig. S4F). Thus, composition feedback accelerates recovery when coexistence is possible and extends the functional time window when takeover cannot be avoided.

The factorization *f* = *pr* also defines the limit of this compensation. Because *r* ≤ 1, we have *f* ≤ *p*. Switching can compensate for loss of responsive cells only while *p* remains large enough to support the target fraction. Long-term full recovery then requires restoration of responsive fraction *p*. One route is selective elimination of non-responsive cells through an additional death rate *γ*_*B′*_ (Fig. 2G), representing selective apoptosis (33), immune surveillance (34, 35), or engineered elimination (36).

With selective elimination, the same nonzero responsive population condition becomes

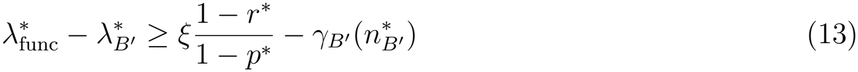

showing that selective elimination expands the range over which responsive cells can persist. With *γ*_*B′*_ (*n*_*B′*_) = *η n*_*B′*_*/*(*n*_*B′*_ + *K*_*B′*_), simulations show that sufficiently strong elimination preserves the responsive fraction *p* and thereby stabilizes the global fraction *f* (Fig. 2H).

Repair provides another route to restore responsive capacity. Inhibited signaling programs can be reactivated, as observed in exhausted T cells after PD-1/PD-L1 blockade (37). Dysfunctional cells can also recover mature identity, as reported for pancreatic *β* cells after insulin therapy or TGF*β*-pathway inhibition (38, 39). These results show how multilayered feedback coordinates population density, responsive capacity, and composition (Fig. 2I). Growth and death regulate total density *n*, repair or selective elimination restore responsive fraction *p*, and switching adjusts *r* to redistribute responsive cells between states.

Beyond persistent non-responsiveness, functional loss can also occur through direct depletion of the target state. We next ask whether composition feedback improves the recovery dynamics.

### Severe functional-state depletion shifts recovery from growth toward switching

We model selective injury by allowing target-state *A* cells to enter a transient injured state *A*′ at rate *ξ*(*t*)(*Materials and Methods, Selective injury*). Injured cells neither contribute to target function nor undergo switching and are subsequently cleared by death (Fig. 3A). In the rapid-clearance limit, *p* ≃ 1 and *f* = *pr* ≃ *r*, giving

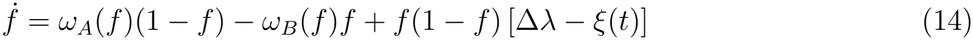

where Δ*λ* = *λ*_*A*_ − *λ*_*B*_. Selective injury thus introduces a transient bias against state *A*.

**Fig. 3.**
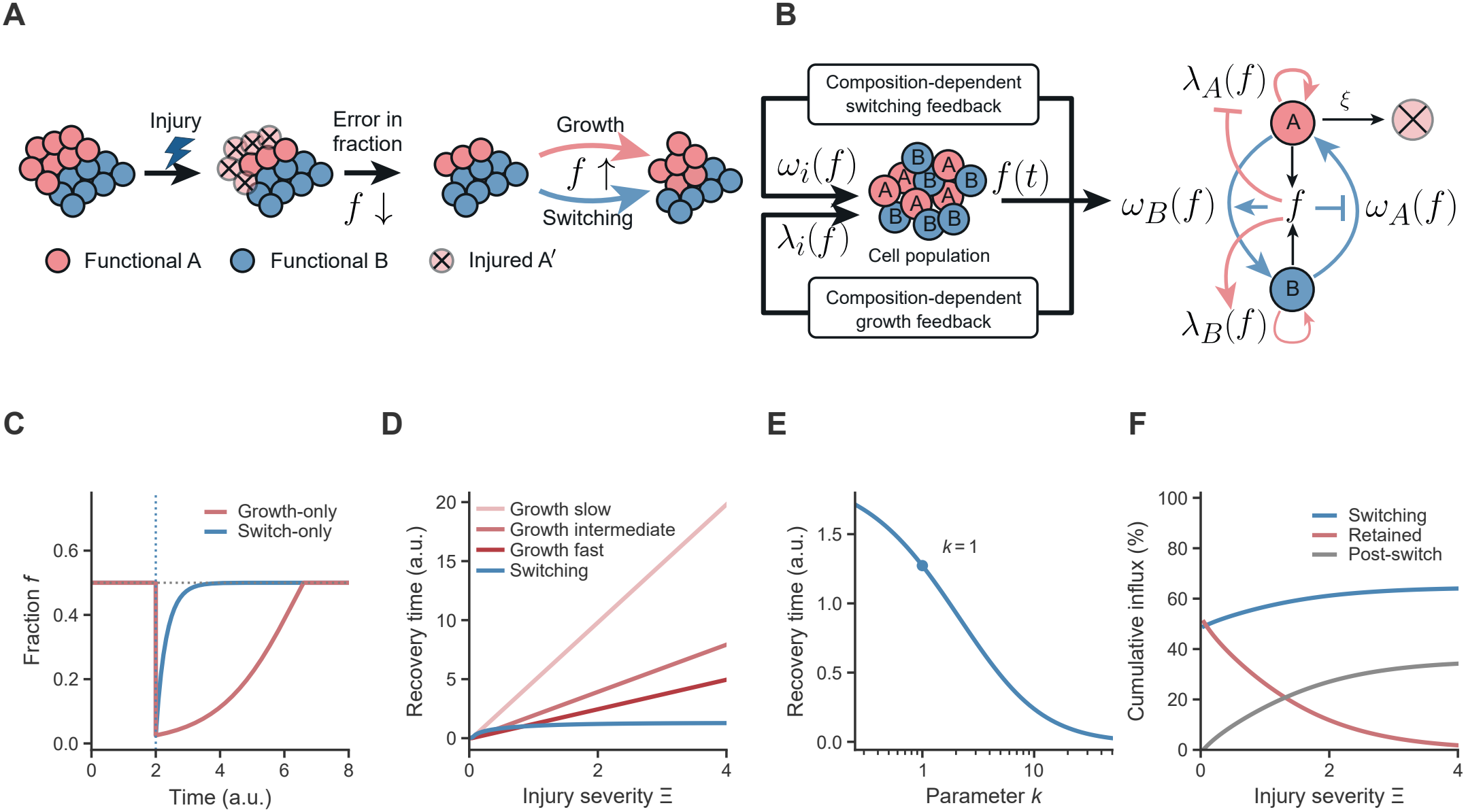
Severe depletion shifts recovery toward state switching. (A) Schematic of selective injury and recovery through growth of surviving *A* cells or switching from *B* to *A*. (B) Feedback architecture and population model. (C) Simulated fraction trajectories after severe injury (Ξ ≈ 3.66), which reduces *f* from 0.5 to 0.025. Growth-only recovery uses Δ*λ* = *λ*_*A*_ − *λ*_*B*_ = 0.8 until *f* returns to 0.5. Switching-only recovery (*k* = 1, Δ*λ* = 0) restores the fraction more rapidly under these conditions. (D) Recovery time versus cumulative injury severity Ξ. As Ξ varies from 0 to 4, the post-injury fraction follows *f* (Ξ) = *f*^\*^*e*^−Ξ^/(1 − *f*^\*^ + *f*^\*^*e*^−Ξ^), with *f*^\*^ = 0.5. Growth advantages of Δ*λ* = 0.2, 0.5, and 0.8 give slow, intermediate, and fast growth-only recovery, respectively. Switching-only recovery uses the parameters in (C). Recovery time is measured from injury until *f* first enters the 2% tolerance band around *f*^\*^ = 0.5. As depletion deepens, growth-only recovery slows, while switching-only recovery time approaches a finite limit. (E) Switching-only recovery time as *k* varies from 0.25 to 50, using the injury in (C) and the recovery criterion in (D). At *f*^\*^ = 0.5, this parameterization gives *G*_*f*_ = *k*, and increasing the gain shortens recovery. (F) Cumulative shares of positive influx into state *A* under combined switching and growth (*k* = 1, Δ*λ* = 0.8) across the injury severities in (D). Influx from direct *B*-to-*A* switching, growth of surviving *A* cells, and subsequent growth of converted cells is integrated from injury until entry into the recovery band. All curves are deterministic.

Starting from *f*\* = *f*_target_, we define cumulative injury as 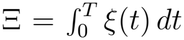. Neglecting growth and switching during a short injury pulse, the post-injury fraction is

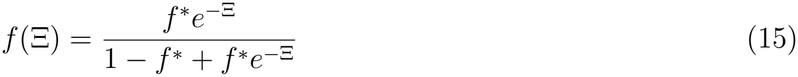

As cumulative injury increases, the fraction of cells in state *A* approaches zero.

Recovery can proceed through expansion of surviving *A* cells or conversion of the remaining *B* pool (Fig. 3B). Recovery speed is important because prolonged dysfunction promotes disease progression. For example, sustained hyperglycaemia can destabilize islet-cell identity (40), while delayed recovery after acute kidney injury is associated with greater chronic kidney disease risk (41). We therefore compare recovery times of the two recovery routes at a fixed relative tolerance *ϵ* of *f*\*.

For the monotone switching laws used here, the net switching flux remains positive from *f* = 0 to the recovery threshold, including after severe injury as *f* (Ξ) → 0. Near *f*\*, the local recovery time 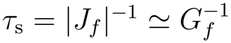 when composition feedback dominates. By contrast, growth-only recovery requires surviving *A* cells, and a finite maximal growth advantage Δ*λ*_max_ imposes the strong-injury bound 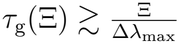 (*Materials and Methods, Recovery analysis*). Growth-mediated recovery therefore slows with depletion and becomes impossible after complete loss of *A*. Simulations illustrate these contrasting recovery trajectories after severe injury (Fig. 3C) and their dependence on injury severity and growth advantage of *A* cells (Fig. 3D). Increasing the composition-feedback parameter *k* raises feedback gain *G*_*f*_ and further accelerates switching-mediated recovery (Fig. 3E).

When switching and growth act together, we integrate positive influxes into state *A* from injury onset to the recovery threshold, distinguishing direct switching, retained-*A* growth, and growth of converted cells after switching. In simulations, deeper injury shifts their cumulative shares toward direct switching and post-switch growth (Fig. 3F). More generally, when switching depends on both population density *n* and composition *f* through *ω*_*i*_(*n, f*), the influence of each variable depends on how much it changes and how sensitive switching is to that variable. During severe injury, a sharp decline in *f* can therefore drive switching toward the depleted state if cells in the alternative state are sufficiently sensitive to changes in composition.

In natural multicellular systems, cell-to-cell signaling allows cells to sense and respond to the loss of functional cells. We next ask how such signaling promotes state conversion and thereby shifts the balance of recovery from growth toward switching.

### Insulin-mediated feedback can adapt to *β*-cell depletion via *α*-to-*β* conversion

Pancreatic islets contain several endocrine cell types, of which insulin-producing *β* cells are the most abundant. Loss of *β* cells reduces the capacity for insulin secretion and disrupts glucose homeostasis. After partial loss, surviving *β* cells can replenish functional mass through self-renewal (42, 43). After near-total depletion, *α*-to-*β* conversion and other forms of endocrine plasticity contribute substantially to recovery (23, 24). Insulin signaling can stabilize *α*-cell identity (44), and inhibiting intra-islet insulin signaling increases the proportion of *α* cells that function like *β* cells and express insulin (45). We therefore asked whether insulin signaling regulates adaptation to *β*-cell depletion via growth- and switching-mediated recovery.

We couple the population model to insulin–glucose dynamics, representing functional *β* cells as state *A, α* cells as state *B*, and injured *β* cells as state *A*′. Elevated glucose stimulates insulin secretion by *β* cells. Insulin, in turn, suppresses hepatic glucose production and promotes glucose uptake by peripheral tissues (Fig. 4A). We describe this feedback through the dynamics of plasma insulin concentration *s* and glucose concentration *g*,

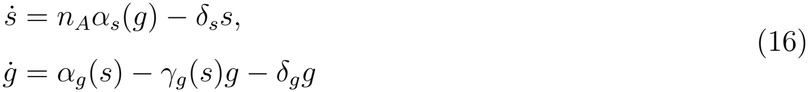

**Fig. 4.**
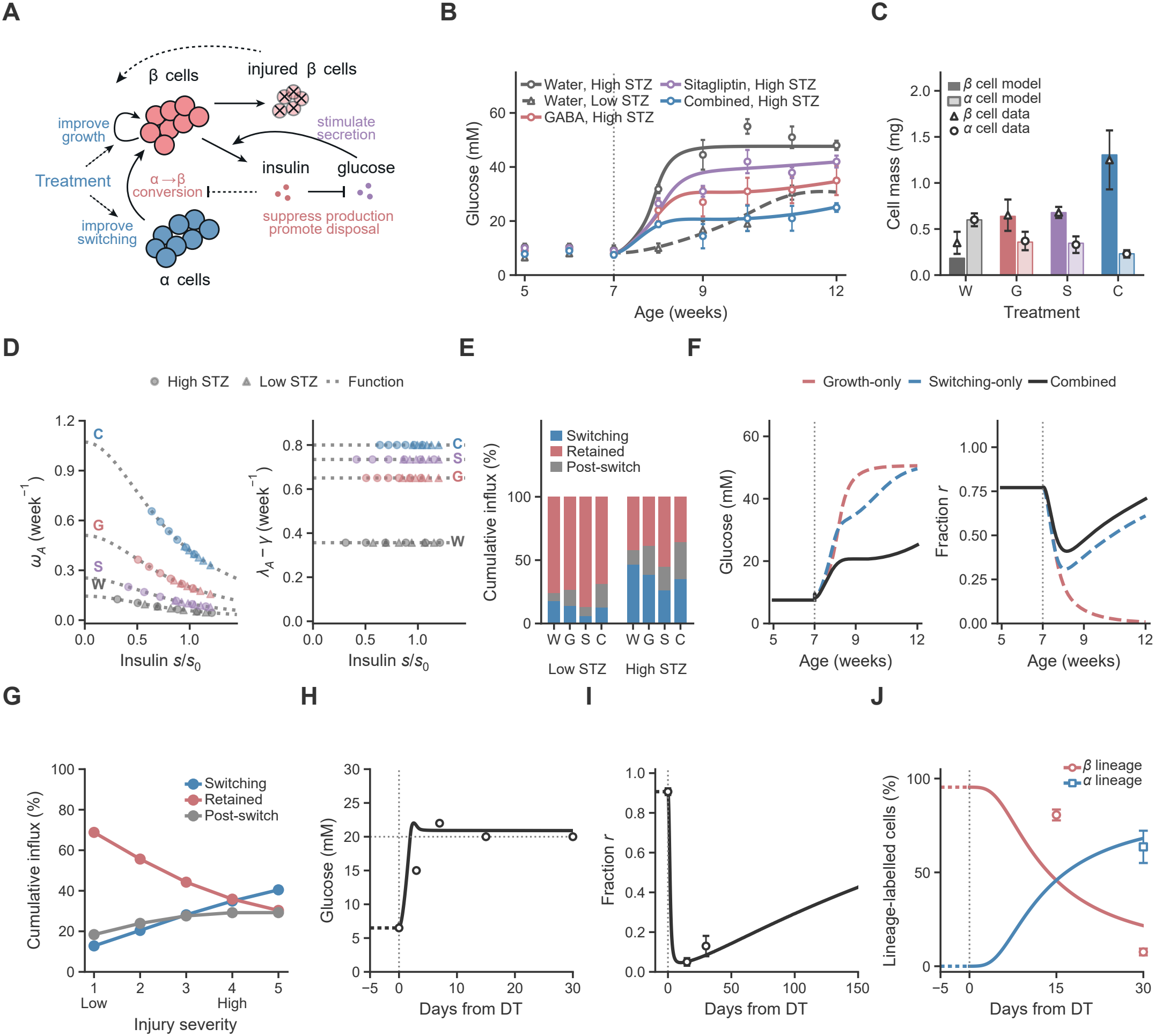
Insulin feedback couples pancreatic endocrine recovery to switching and growth. (A) Schematic of pancreatic injury, insulin–glucose feedback, and treatment-dependent recovery through *α*-to-*β* cell switching and *β* cell growth. (B) Blood glucose after high-dose streptozotocin (STZ) across treatments and after low-dose STZ in the water control. Open symbols show the reported mean ± SD. Lines show simulations initialized at the measured week-7 glucose level. Circles and solid lines denote high-dose STZ, and triangles and dashed lines denote low-dose STZ. Treatments are water (W), *γ*-aminobutyric acid (GABA, G), sitagliptin (S), and GABA plus sitagliptin (C). (C) *β*- and *α*-cell masses at week 12 after low-dose STZ. Bars show model values. Open triangles and circles show measured *β*- and *α*-cell masses, respectively (mean *±* SD, *n* = 5 mice per treatment). (D) Insulin-dependent switching rates *ω*_*A*_(*s*) = *ρω*_max_*/*{1 + [(*s/s*_0_)*/K*_*s*_]^2^} (left) and *β*-cell net growth rates *λ*_*A*_ − *γ* (right). The switching multipliers *ρ* and net growth rates are treatment-specific and shared across STZ doses. Dotted lines show the prescribed functions. Circles and triangles mark points along simulated high- and low-dose trajectories, respectively. (E) Model-predicted contributions of direct *α*-to-*β* switching, growth of surviving *β* cells, and subsequent growth of converted cells to positive *β*-cell influx. Each contribution was integrated over weeks 7–12 and expressed as a fraction of total positive influx for that treatment and dose. (F) Simulated blood glucose and the functional *β*-cell fraction within the responsive pool, *r*, after high-dose STZ with combination treatment. The growth-only simulation sets the *α*-to-*β* switching rate *ω*_*A*_ to zero, and the switching-only simulation sets the net *β*-cell growth rate to zero. (G) Predicted influx shares under combination treatment as injury severity increases, with a common initial state and fixed recovery parameters. Levels 1 and 4 correspond to the low- and high-dose injury pulses, respectively. (H) Blood glucose after near-total *β*-cell ablation. Open circles show reported measurements. The line shows the simulated response with external insulin support triggered when blood glucose reaches approximately 20 mM. (I) Functional *β*-cell fraction within the responsive pool, *r*. Experimental estimates of *r* were calculated as *m*_*β*_*/*(*m*_*β*_ + *m*_*α*_) from the measured cell masses, with error bars propagated from the reported mass uncertainties. (J) *β*- and *α*-lineage reporter fractions among insulin-positive cells. Open symbols show lineage measurements with SEM (*n* = 3 for the *β* lineage and *n* = 5 for the *α* lineage). Data in (B) and (C) are from Liu et al. (47), and data in (H)–(J) are from Thorel et al. (23). All simulations are deterministic.

Here, *α*_*s*_(*g*) is the insulin secretion rate per unit of functional *β*-cell density, and *n*_*A*_ = *nf* is the density of these cells. The full model captures the transient insulin response to glucose reported by Alcazar and Buchwald (46) (Fig. S5A,B, *Materials and Methods, Insulin–glucose model and parameter estimation*.).

Insulin and glucose dynamics occur on shorter timescales than changes in endocrine cell abundance and composition. Treating *n* and *f* as approximately constant, the coupled quasi-steady-state concentrations satisfy

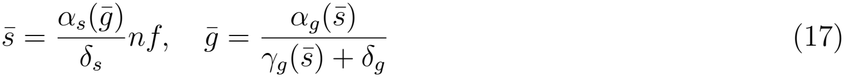

Provided that insulin secretion increases with glucose, the quasi-steady insulin signal remains a monotonically increasing function of the functional *β*-cell fraction at fixed density 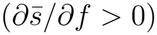.

To capture the inhibitory effect of insulin signaling on *α*-cell plasticity, we model the *α*-to-*β* switching rate as a decreasing Hill function of insulin concentration,

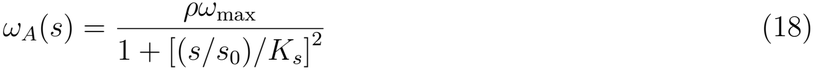

where *s*_0_ is the reference insulin signal, *K*_*s*_ is the normalized insulin concentration at half-maximal switching, and *ρ* sets the treatment-dependent switching amplitude (*Materials and Methods, Endocrine population dynamics and parameter estimation*.). At fixed density, the coupled insulin–glucose dynamics therefore give rise to an effective composition-dependent switching response,

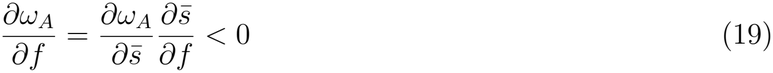

Thus, depletion of functional *β* cells promotes *α*-to-*β* switching through a reduction in the shared insulin signal.

Liu et al. monitored blood glucose for five weeks after low- or high-dose streptozotocin (STZ) injury in mice (47). The higher dose caused a greater rise in blood glucose. Among the high-dose groups, mice receiving both sitagliptin and *γ*-aminobutyric acid (GABA) showed the smallest rise. With a treatment-specific switching amplitude *ρ*, the model captured the blood glucose trajectories (Fig. 4B), and the treatment-dependent differences in *β*- and *α*-cell mass measured at week 12 after low-dose injury (Fig. 4C). Additional comparisons with low-dose blood glucose trajectories and glucose- and insulin-tolerance tests are shown in Fig. S5C, D. Compared with the water control, all three treatments increased both the *α*-to-*β* switching rate at a given insulin concentration and the net growth rate of *β* cells in the fitted model (Fig. 4D).

We quantified the contributions of direct *α*-to-*β* switching, growth of surviving *β* cells, and subsequent growth of converted cells to cumulative *β*-cell influx. Surviving *β*-cell growth accounted for a smaller share after high-dose than after low-dose injury, while conversion and growth of converted cells accounted for a larger share (Fig. 4E). After high-dose injury, few *β* cells remained to proliferate, but switching could still recruit cells from the remaining *α*-cell pool. Combining growth and switching improved recovery of both the functional *β*-cell fraction and glucose control (Fig. 4F). Across injury severities, the predicted contribution of switching and subsequent growth of converted cells increased progressively with depletion (Fig. 4G).

Thorel et al. provided a complementary dataset under extreme depletion by diphtheria toxin (DT) treatment (Fig. S5E). After ablation of approximately 99.6% of *β* cells, lineage tracing showed that pre-existing *α* cells contributed substantially to the regenerated *β*-cell population (23). With insulin support, the model captured the reported blood glucose trajectory (Fig. 4H). The simulated functional *β*-cell fraction within the responsive pool, *r*, fell sharply and then partially recovered as *α*-derived cells entered the functional *β* state (Fig. 4I, Fig. S5F). The lineage predictions were compared with *β*-lineage measurements at days 15 and 30 and an *α*-lineage measurement at day 30 (Fig. 4J).

In the pancreatic model, only functional *β* cells secrete insulin, and therefore its quasi-steady concentration encodes their fraction, supporting robust fraction control through composition-dependent switching. We next seek more general principles specifying when signal production and switching sensitivity guarantee fraction sensing and high-gain feedback.

### State-specific signaling provides high gain for robust switching feedback

We propose a bistable circuit in which the ON and OFF states correspond to *A* and *B*, respectively (Fig. 5A). The transcription factor *X* activates its own expression and that of the enzyme *H*, which produces the shared signal *S*. Both proteins undergo signal-dependent degradation. Given their shared regulation, we assume that *X* and *H* follow the same normalized kinetics and describe their expression with a single variable *x* (*Materials and Methods, Bistable circuit model and simulation*).

**Fig. 5.**
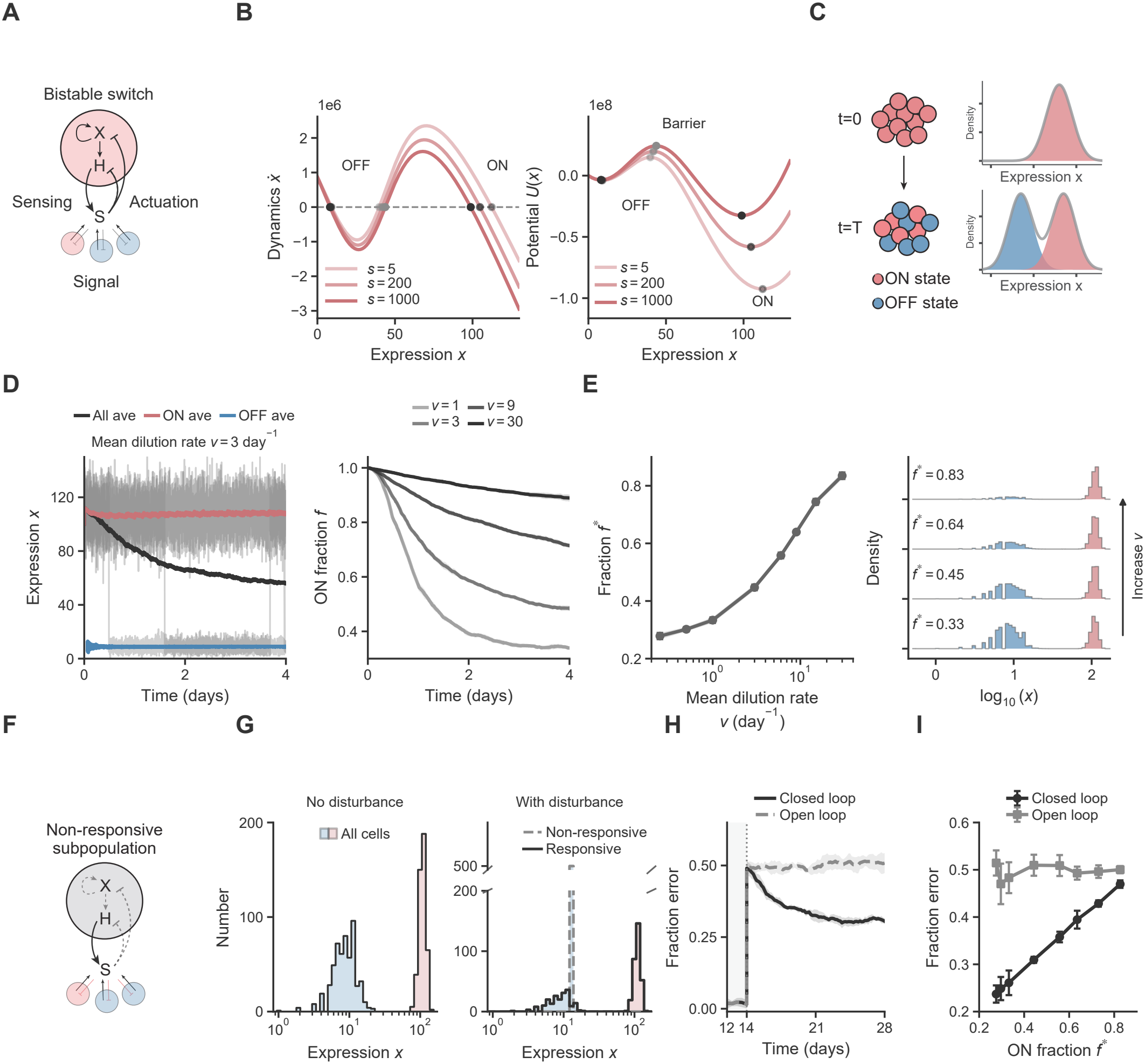
State-specific signaling and bistable switching generate high-gain feedback on population composition. (A) Schematic of bistable circuit coupled to a shared signal *S*. ON cells produce more signaling molecules than OFF cells. The signal promotes degradation of both *X* and *H*, providing negative feedback on the ON fraction. (B) Deterministic drift 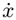 and effective potential *U* (*x*; *s*) at *s* = 5, 200, and 1000 *µ*M. Points indicate stable and unstable equilibria. (C) Schematic of an initially all-ON population separating into ON and OFF subpopulations. (D) Stochastic trajectories initialized at *x* = 100 in every cell and *s* = 0. Cells with expression level *x* > 40 are classified as ON. At a mean dilution rate of *ν* = 3 day^−1^ (left), thin lines show five individual cells and thick lines show the population mean and the means for cells currently ON or OFF. The right panel shows the ON fraction over the first 4 days at *ν* = 1, 3, 9, and 30 day^−1^. (E) Baseline ON fractions averaged over days 11–14 for eight dilution rates from 0.25 to 30 day^−1^ (left). Day-14 expression distributions at the four rates in (D) pool 6,000 cells per condition and are scaled separately for display (right). (F) Schematic of non-responsive cells that remain in the OFF state (*x* = 13). (G) Expression distributions under closed-loop feedback at *ν* = 3 day^−1^ immediately before replacement on day 14 (left) and on day 28 (right). Filled distributions show all cells in the corresponding population. Solid and dashed outlines show responsive and non-responsive cells, respectively. (H) Fraction error *E*(*t*) = |*f* (*t*) − *f* ^*^|/*f* ^*^ over days 12–28 for the replacement in (G). In closed loop, signal production responds to the current ON fraction. In open loop, the unperturbed signal is replayed. (I) Fraction error across the eight reference fractions set by *ν*, calculated from each replicate’s mean ON fraction over days 25–28. With half the population permanently OFF, the maximum attainable ON fraction is 0.5. Each simulated population comprises 1,000 cells. In (D, right), (E, left), and (H), lines show means and shading indicates *±*1 SD across six independent populations. Error bars in (E, left) and (I) indicate SD. Panels (D, left) and (G) show representative populations.

ON and OFF cells produce *S* at different levels, *s*_on_ and *s*_off_, respectively. When signal mixing and relaxation are fast relative to population dynamics, the mean signal concentration satisfies

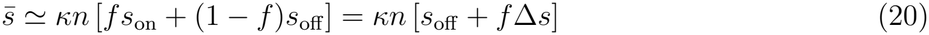

where *f* is the ON fraction, Δ*s* = *s*_on_ − *s*_off_, and *κ* accounts for signal production, exchange, and removal. At fixed density *n* = *n*\*, the sensitivity of the signal to composition is

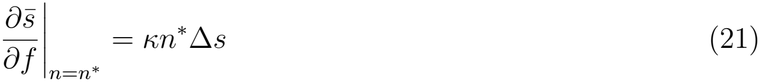

Thus, the shared signal encodes the ON fraction whenever the two states differ in signal output.

The signal closes the feedback loop through signal-dependent degradation, which alters the intracellular drift 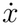 and the effective potential 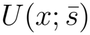 (Fig. 5B). In the bistable regime, increasing 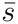 raises the barrier to entering the ON state and lowers the barrier to leaving it (Fig. 5B). Near a reference signal 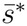, a first-order expansion of the log switching rates gives 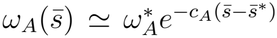 for OFF-to-ON switching and 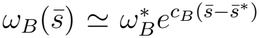 for ON-to-OFF switching, where 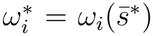 and *c*_*A*_, *c*_*B*_ > 0 quantify the respective signal sensitivities (Fig. S6A, B).

At an interior equilibrium *f*\* with mean signal 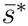, combining Eqs. (5) and (21) gives the composition feedback gain

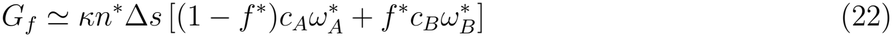

The gain therefore depends on both the sensitivity of signal production to population composition and the sensitivity of switching to the shared signal. For Δ*s* > 0, an increase in the ON fraction raises the signal, suppressing entry into the ON state and promoting exit. Both responses drive the fraction back toward *f*\*.

In stochastic simulations, an initially all-ON population separates into ON and OFF subpopulations and converges to a reproducible ON fraction (Fig. 5C and D). Increasing the mean dilution rate *ν* enhances signal removal (Fig. S6C), shifting the balance of switching toward the ON state and increasing the baseline ON fraction (Fig. 5D and E).

To test whether this feedback compensates for persistent loss of responsiveness, we randomly replace half the population with permanently OFF, non-responsive cells (Fig. 5F). The resulting reduction in signal production shifts the remaining responsive cells toward the ON state, partially restoring the global ON fraction (Fig. 5G, Fig. S6D). Compared with open-loop simulations in which the signal is replayed as an external input, closed-loop feedback reduces the relative fraction error across the target fractions tested (Fig. 5H and I, Fig. S6E). Increasing the signal production difference Δ*s*, or the signal-induced degradation coefficient that raises both *c*_*A*_ and *c*_*B*_, generally reduces error over the scanned ranges (Fig. S6F), consistent with the gain dependence in Eq. (22).

These results identify two quantitative principles for high-gain switching feedback. A large difference in signal output between states enhances composition sensing, while a sensitive switching response strengthens the restoring feedback. Guided by these principles, synthetic circuits can be designed by coupling a bistable switch with a large ON-to-OFF expression ratio to a cell-to-cell signaling system that sensitively regulates switching in both directions. This design provides a general route to robust and tunable fraction control in engineered multicellular systems.

## Discussion

Cell-state plasticity allows individual cells to change their roles while the population maintains a stable division of labor. When cells that perform a specialized function grow more slowly than other cells, their fraction can decline even if total population density remains constant. Our results show how composition-dependent switching can compensate for this growth disadvantage. As the functional fraction decreases, cells become more likely to enter the functional state and less likely to leave it. Individual plasticity can thus help sustain collective function under persistent selection.

Our framework provides a control-theoretic interpretation of the two widely observed forms of cell-state plasticity. The fundamental distinction lies in whether population composition feeds back on individual switching rates. With constitutive plasticity, switching operates in open loop, as proposed to explain the recovery of phenotypic proportions in breast cancer cell lines after sorting (12). Sorting changes the initial proportions while leaving the equilibrium unchanged. Persistent differences in growth rates, however, can shift the equilibrium itself. With adaptive plasticity, shared signals close the feedback loop by coupling individual cell-state transitions to population composition. Our analysis shows how this population-level feedback reduces the sensitivity of the equilibrium fraction to persistent growth difference.

Adaptive plasticity can ease the trade-off between individual cell-state persistence and population responsiveness (4, 48). This flexibility is particularly important when some cells lose responsiveness to regulatory signals or an injury selectively depletes a functional state. In both cases, compensation may require otherwise unaffected cells to change state. Because these cells cannot infer the extent of the loss from their own state alone, they need feedback on population composition or collective output to adjust their response. Single-cell variability can thus contribute to population-level robustness, consistent with previous work showing that cell–cell signaling coupled to negative feedback can reduce population noise while increasing single-cell variability (49).

Our findings also raise an open question about population robustness across timescales. How long a population can sustain such compensation may depend on how short- and long-term feedback mechanisms interact. Our model shows that as non-responsive cells accumulate, feedback shifts a larger share of the remaining responsive cells into state *A*. This helps maintain the functional fraction but leaves fewer cells available to compensate for subsequent losses. Short-term homeostasis can thus conceal a progressive loss of resilience. In tissues, aging and prior injury can alter both the abundance and responsiveness of cells available for repair (50, 51). Therefore, elimination and repair feedback become important in maintaining long-term homeostasis. Extending the model to account for age-dependent changes in responsiveness could help predict when compensation begins to fail. For example, repeated perturbations could test whether resilience declines before the functional fraction changes appreciably.

Short-term compensation and long-term recovery can also involve different mechanisms after selective injury. Our analysis suggests that the relative contributions of switching and proliferation depend on both injury severity and the stage of recovery. In the pancreatic model, surviving *β* cells can rapidly increase insulin secretion, whereas restoring functional *β*-cell mass takes longer. After severe depletion, few *β* cells remain to proliferate, and the model predicts a greater contribution from *α*-to-*β* conversion and subsequent proliferation of converted cells. A large lineage contribution at the end of recovery could arise from relatively few early conversions. This dependence on injury severity may also help explain conflicting debate on the ability of GABA to promote *α*-to-*β* conversion in diabetic mice and mice with intact islets (52, 53). Combining longitudinal lineage tracing with proliferation measurements across injury severities could help distinguish new conversions from the expansion of previously converted cells.

Recovery at one level, however, does not guarantee recovery at another. Switching can restore the target fraction while total cell number remains low. Growth can restore cell number while the responsive fraction continues to decline. These observations highlight the importance of multilayered feedback in coordinating population density, composition, and responsive capacity across timescales.

This need for coordination has direct implications for synthetic biology. Even when a genetic circuit functions reliably in individual cells, collective function can deteriorate as population composition changes. Our framework extends single-cell design principles to the population level. At fixed density, the expected range of growth-rate differences and the acceptable deviation from the target fraction guide the choice of feedback gain. The target fraction also sets a lower bound on the proportion of cells that must remain responsive. Beyond high-gain switching feedback, integral feedback for robust perfect adaptation (54) could also be extended to population-level regulation through cell–cell signaling (55). Together, these principles can guide the design of multicellular systems that sustain a stable division of labor as their constituent cells grow, diversify, and evolve.

## Materials and Methods

### Population models and analysis

Deterministic population dynamics were modeled using ordinary differential equations (ODEs) for cell densities in states *A* and *B*. In the open-loop model, growth, death, and switching rates were constant, yielding linear population dynamics. A change of variables from (*n*_*A*_, *n*_*B*_) to (*n, f*) separated total density from the functional fraction. Steady states, local stability conditions, and parameter sensitivities were derived analytically (*Supplementary Materials*, section S1).

For Fig. 1 and Figs. S1–S3, stochastic fluctuations in growth, death, and switching were included. In normalized units, densities were numerically equal to cell counts. The stochastic differential equations (SDEs) were

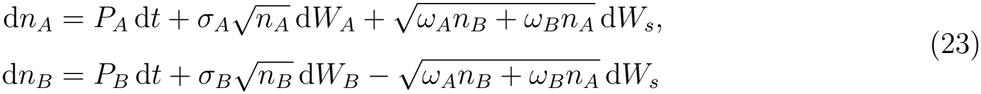

where *P*_*A*_ and *P*_*B*_ are the deterministic drifts in Eq. (1), and *σ*_*A*_ and *σ*_*B*_ set the growth and death noise amplitudes. The processes *W*_*A*_, *W*_*B*_, and *W*_*s*_ are independent standard Wiener processes. Switching noise enters with opposite signs and cancels in d*n*. Simulation procedures and parameter values are provided in the *Supplementary Materials*, section S2 and Table S2, respectively.

### Disturbance models and analysis for non-responsiveness and injury

The deterministic two-state model was extended to include a persistent non-responsive state *B*′ or a transient injured state *A*′. The drifts *P*_*A*_ and *P*_*B*_ used the total density of all three states and the global functional fraction *f* = *n*_*A*_*/n*. Switching was restricted to responsive cells in states *A* and *B*. All simulations in Figs. 2 and 3 were deterministic.

#### Persistent non-responsiveness

Irreversible *B*-to-*B*′ conversion at a constant rate *ξ* gave

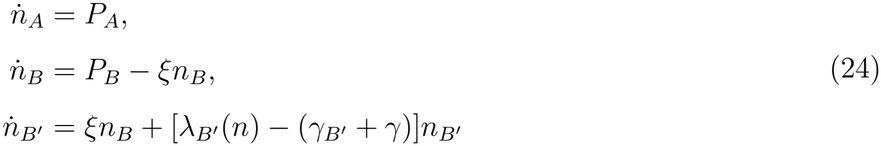

Selective elimination added *γ*_*B′*_ (*n*_*B′*_) = *ηn*_*B′*_*/*(*n*_*B′*_ + *K*_*B′*_) to the baseline death rate *γ*. An initial transfer to *B*′ at *t* = 20 was followed by continuous conversion at *ξ* = 0.05. Derivations, panel-specific disturbance protocols, and recovery and collapse criteria are provided in the *Supplementary Materials*, section S3.

#### Selective injury

Cells entered a non-growing state *A*′ at rate *ξ*(*t*) and were cleared at rate *γ*_*A′*_ :

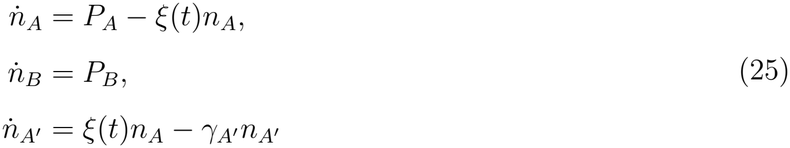

In Fig. 3, rapid injury and clearance were implemented at *t* = 2 by multiplying *n*_*A*_ by *e*^−Ξ^ while holding *n*_*B*_ fixed, with *ξ*(*t*) = 0 during recovery. Recovery used growth alone (*ω*_*A*_ = *ω*_*B*_ = 0), switching alone (Δ*λ* = 0), or both. Under combined regulation, positive influxes from direct switching and growth of surviving and converted cells were integrated to the recovery threshold and normalized by their sum. **Recovery analysis**. Starting from *f* = *f*_target_ before injury, recovery was defined by *f*_*ϵ*_ = (1 − *ϵ*)*f*_target_, with *ϵ* = 0.02. For *f* (Ξ) < *f*_*ϵ*_, switching alone gives

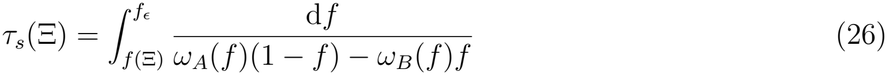

For the monotone switching laws used here, this time remains finite as *f* (Ξ) → 0 provided that *B* cells remain. Under growth alone with Δ*λ*(*t*) ≤ Δ*λ*_max_ and Δ*λ*_max_ > 0,

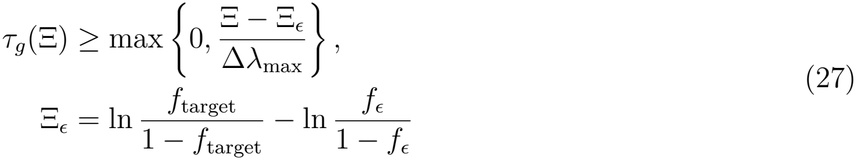

Equality holds for a constant growth advantage Δ*λ*_max_. Derivations and simulation settings are provided in the *Supplementary Materials*, section S4.

### Pancreatic model and data analysis

Islet perifusion data were obtained from Alcazar and Buchwald (46), STZ treatment data from Liu et al. (47), and near-total ablation data from Thorel et al. (23). Cell mass served as a proxy for abundance, with *r* = *m*_*β*_*/*(*m*_*β*_ + *m*_*α*_).

#### Insulin–glucose model and parameter estimation

The model assumed a well-mixed environment and a common glucose-dependent secretion law for functional *β* cells. Glucose stimulated insulin secretion and delayed inhibition through an intermediate *c*; insulin suppressed glucose production and promoted clearance. For population dynamics, *c* was approximated by its quasi-steady value, yielding Eq. (16). Parameters were estimated by bounded nonlinear least squares using perifusion, tolerance-test, and recovery data.

#### Endocrine population dynamics and parameter estimation

Surviving and converted *β* cells were tracked as 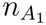 and 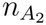, with 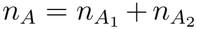. STZ injury was represented by a dose-specific pulse shared across treatments. Net growth rates *λ*_*A*_ −*γ* and *λ*_*B*_ −*γ* and the switching multiplier *ρ* were treatment-specific and shared across doses. For near-total ablation, glucose regulation and switching depended on endogenous plus exogenous insulin, with supplementation approximated during the first 150 days.

Growth-only and switching-only comparisons set *ω*_*A*_ = 0 and *λ*_*A*_ − *γ* = 0, respectively, while retaining *λ*_*B*_ −*γ*. Contributions from direct switching and net growth of surviving and converted *β* cells were integrated over weeks 7–12 and normalized by their sum. Full dynamics, calibration procedures, parameter conversions, and numerical settings are provided in the *Supplementary Materials*, section S5, with parameter values in Table S3.

### Bistable circuit model and simulation

#### Intracellular dynamics and shared signaling

The transcription factor *X* and enzyme *H* were assumed to have proportional expression and identical normalized kinetics, represented by one stochastic variable *x*_*i*_ per responsive cell. The birth and death propensities were

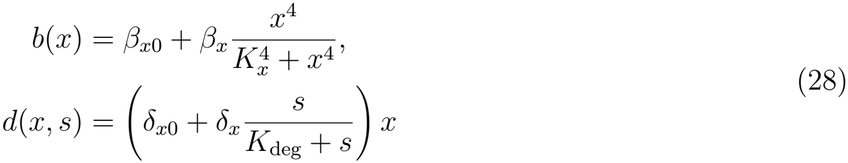

where *β*_*x*0_ and *β*_*x*_ are basal and inducible production rates, *δ*_*x*0_ and *δ*_*x*_ are basal and signal-induced degradation coefficients, and *K*_*x*_ and *K*_deg_ are the corresponding half-maximal response levels.

Signal production was approximated by fixed ON- and OFF-state mean outputs, 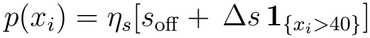, where *η*_*s*_ is a production coefficient (day^−1^). For *N* cells of volume *v* in medium volume *V*, rapid membrane exchange and a negligible cellular volume fraction (*nv* ≪ 1, *n* = *N/V*) gave

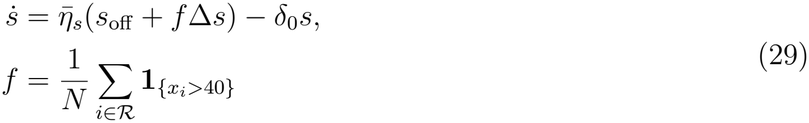

where 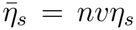, *δ*_0_ is the intrinsic signal loss rate, and *R* is the set of responsive cells. Medium exchange without cell removal gave 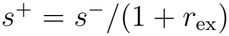, with *r*_ex_ = *νT*_ex_, where *ν* is the mean dilution rate and *T*_ex_ the exchange interval. The compartment model, reduction, and coefficient *κ* in Eq. (20) are derived in the *Supplementary Materials*, section S6.

#### Potential barriers and switching rates

At ten fixed signal levels, switching rates were estimated from direct stochastic simulations by dividing threshold-crossing counts by pooled OFF or ON dwell times. With molecular parameters fixed, a Kramers-type relation (56) was fitted by constrained least squares,

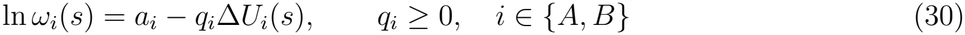

where Δ*U*_*i*_ are the switching barriers. Potential definitions, barrier calculations, and signal sensitivities are provided in the *Supplementary Materials*, section S6.

#### Stochastic simulations

The model uses parameters calibrated against the response of a bistable circuit with auxin-mediated feedback (Table S4). For Fig. 5, six populations of 1,000 cells were simulated for 28 days at each of eight dilution rates. On day 14, paired closed- and open-loop simulations replaced the same 500 randomly selected cells with permanently OFF, non-responsive cells. Closed-loop production followed the current ON fraction; open-loop simulations replayed the unperturbed periodic signal. Means and sample SDs were calculated across populations. Numerical procedures, dilution rates, and sampling intervals are provided in the *Supplementary Materials*, section S6.

## Acknowledgments

The author thanks Richard M. Murray and Michael B. Elowitz for their advice on the initial ideas for this study, Ronghui Zhu for supporting the calibration of the circuit model, and Ronghui Zhu and Fangzhou Xiao for discussions and feedback.

## Author contributions

X.R. conceived the study, developed the theoretical and computational framework, analyzed the data, and wrote the manuscript.

## Competing interests

The author declares no competing interest.

## Data, code, and materials availability

All data, code, and supporting materials needed to reproduce the analyses and figures are available on GitHub at https://github.com/IcyPiePie/Robust-Fraction-Control.

## Supplementary Materials

Supplementary Methods (sections S1 to S6)

Figs. S1 to S6

Tables S1 to S4

## Notes

### Competing Interest Statement

The authors have declared no competing interest.

